# An effective protocol for shoot regeneration from suspension-derived cells of five different apple cultivars

**DOI:** 10.64898/2026.12.17.774774

**Authors:** Xavier Gaudet, Jonathan Ohnmacht, Sophie Watts, Bruno Studer, Giovanni A.L. Broggini

**Author notes:** These authors contributed equally (Xavier Gaudet, Jonathan Ohnmacht).

## Abstract

Cultivar improvement by genome editing in clonally propagated crops such as apple (*Malus* x *domestica* Borkh.) requires the generation of uniform, non-chimeric plants from single edited cells while preserving cultivar-specific traits. Here, a regeneration protocol from single apple cells derived from suspension cultures of five apple cultivars (‘Bonita’, ‘Gala Galaxy’, ‘Golden Delicious’, ‘Ladina’ and ‘Mariella’) was established. Single cells were embedded in an alginate matrix, cultured, and the newly formed calli were eventually released and transferred to semi-solid media for meristem formation by organogenesis. Across five experimental repetitions, the mean meristem induction efficiency (MIE) varied significantly among cultivars from 0.7% to 33.3%. Also the division rate of single cells differed significantly between cultivars. The use of nursing cultures significantly improved proliferation of embedded single cells for all tested cultivars, resulting in plating efficiencies of up to 44%. Genotyping of tissue derived from mixtures of single cells from multiple cultivars revealed that less than 10% of the calli were chimeric, and no chimeric meristems and shoots were observed. Combined with efficient transient genome editing methods, e.g. DNA-free approaches, this protocol can contribute to the advancement of transgene-free genome editing in this important fruit crop.

## Introduction

Improving agronomical traits of a crop with genome editing involves the introduction of mutations at specific genomic loci, mostly by inducing DNA double strand breaks (DSB) within coding sequences. Mutations arise as a consequence of error-prone DNA repair processes, leading to independent sequence alterations in each plant cell in which a DSB has occurred. Genome editing is most conveniently achieved in plants by generating transgenic lines carrying a transfer DNA (T-DNA) through *Agrobacterium*-mediated stable transformation that expresses the CRISPR-Cas9 system. However, this transgenic approach does not necessarily produce uniformly edited cells if the targeted tissue is a population of cells (i.e. leaf explant or callus tissue), as this can lead, via organogenesis, to chimeric plants (Charrier et al., 2019). One alternative approach is to edit single apple cells and regenerate whole plants from these edited cells. The benefit of this approach is two-fold: First, it allows for plants to be generated with a uniform mutation from single-cell origin. Second, it has potential for transient delivery of genome editing components, thus avoiding the integration of transgenes. This is an especially beneficial approach in apple (*Malus x domestica* Borkh.) because T-DNA introduced for genome editing cannot be segregated away by crossing without compromising the phenotypic integrity of the cultivar.

The delivery of Cas9/sgRNA ribonucleoprotein (RNP) complexes into protoplasts (single cells lacking cell walls) of various plant species, including apple, has been demonstrated as an effective strategy for genome editing that avoids the use of T-DNA (Woo et al., 2015; Malnoy et al., 2016). However, plant regeneration from apple protoplasts remains a major bottleneck in this genome editing approach, likely due to the impacts of digesting and restoring the cell wall. Along with other woody perennial species, there are only a few successful reports of plant regeneration from apple protoplasts which could not be reproduced in recent years (Ai-Ping et al., 1995; Patat-Ochatt et al., 1988; Patat-Ochatt, 1993; Perales and Schieder, 1993; Saito and Suzuki, 1999; Wallin and Johansson, 1990).

One source of plant tissue with a high regenerative potential are suspension cultures (Thorpe, 1994). These are a form of liquid *in vitro* plant culture that contain calli, cell-aggregates and de-differentiated single cells (Henshaw et al., 1966). The use of apple suspension cultures has been reported multiple times for protoplast isolation and polyphenol extraction for cosmetic purposes (Patat-Ochatt et al., 1988; Ai-Ping et al., 1995; Saito and Suzuki, 1999; Menbari et al., 2021). Suspension culture-derived single cells could represent an alternative to protoplasts for genome editing. Shoots of single-cell origin could be regenerated by first proliferating single cells to form callus, and then differentiating shoots via organogenesis. However, there hasn’t been a report on regenerated plants from suspension culture-derived single cells. Numerous strategies employed in protoplast regeneration protocols may be transferable to protocols using single cells. This includes the embedding of protoplasts at high density in an agarose matrix, which promoted cell division in various plant species like tomato (*Solanum lycopersicum* L.) and tobacco (*Nicotiana tabacum* L.) (Shillito et al., 1983). Also, the peptide growth factor phytosulfokine-α (PSK-α, Matsubayashi et al., 1997) was shown to promote shoot regeneration from protoplasts of sugar beet (*Beta vulgaris* L.; Grzebelus et al., 2012), carrots (*Daucus carota* L.; Maćkowska et al., 2014), and cabbage (*Brassica oleracea* L.; Kiełkowska and Adamus, 2019). Similarly, the use of nursing cultures has been shown to promote protoplast proliferation in soybean (*Glycine max* (L.) Merr.), and grapevine (*Vitis vinifera* L.) (Tricoli et al., 1986; Tricoli and Debernardi, 2024). In this study, we aimed to develop a protocol for the proliferation and regeneration of apple suspension culture-derived single cells, with the long-term goal of enabling the recovery of DNA-free genome-edited plants from individual cells. The robustness of the protocol was evaluated in six genotypes derived from five cultivars by assessing cell proliferation and meristem induction, and the effect of nursing culture was investigated. To assess the risk of chimerism, calli, meristems, and regenerated leaf tissues derived from a mixture of single cells from five genotypes were analyzed using simple sequence repeat (SSR) markers.

## Results

### Initiation of suspension cultures of five apple cultivars and regeneration from single cells

Suspension cultures were successfully initiated from *in vitro* shoot cuttings derived from the five apple cultivars ‘Bonita’, two ‘Gala Galaxy’ lines, ‘Golden Delicious’, ‘Ladina’ and ‘Mariella’ (Fig. 1A). The shoot cuttings formed yellow-brown calli in liquid culture (Fig. 1B), which released single cells into suspension though constant shaking of the suspension (Fig. 1C). Weekly isolation of more than 5 × 10^5^ single cells per 50 mL suspension culture was achieved across all genotypes within one month after initiation. These single cells re-entered the cell cycle and started their first mitotic divisions (Fig. 1D & E) within ten days after embedment at a density of 250 cells/*µ*L in alginate disks. Over the course of six to eight weeks, visible microcalli (0.5 - 1 mm) formed for all cultivars, and multiple thousands of microcalli could be released from one alginate disk (Fig. 1F & G). After being transferred from complete darkness to photoperiod and solid regeneration medium, the released microcalli grew rapidly and turned green (Fig. 1H). Although the first emerging meristems were detected after one month, the majority of the meristems appeared during the second and third month of culturing to semi-solid regeneration medium (Fig. 2B). Usually, there were multiple meristems that emerged from the same callus (Fig. 1I). Meristem induction efficiency (MIE), calculated as percentage of meristems emerging from 50 released calli, was recorded in five independent experiments and allowed for the identification of genotypic effects (*Χ*^2^ test, *p <* 0.001). The genotype ‘Ladina’ showed the lowest MIE mean (0.7%), followed by ‘Mariella’ (5%) and ‘Bonita’ (11.5%), while ‘Golden Delicious’ (18.8%) and the two independent tissue culture lines ‘Gala Galaxy’ IT (33.3%) and ‘Gala Galaxy’ F (23.5%) of the same cultivar, showed the highest MIE (Fig. 2A). According to the MIE recorded three months after release, the genotypes were clustered in four significance groups, of which the two ‘Gala Galaxy’ lines ‘Gala Galaxy’ IT and ‘Gala Galaxy’ F, were significantly separated (*α* = 0.05). The third month marked the ideal time point for transfer of the meristems with their first serrated leaves to the propagation medium to initiate shoot regeneration. A subset of derived meristems resulted in elongated shoots for all five tested genotypes (‘Bonita’: n=10, 100%; ‘Gala Galaxy’ F: n=10, 100%; ‘Gala Galaxy’ IT: n=10, 100%; ‘Golden Delicious’ n=10, 100%; ‘Ladina’: n=12, 66%).

**Fig. 1.**
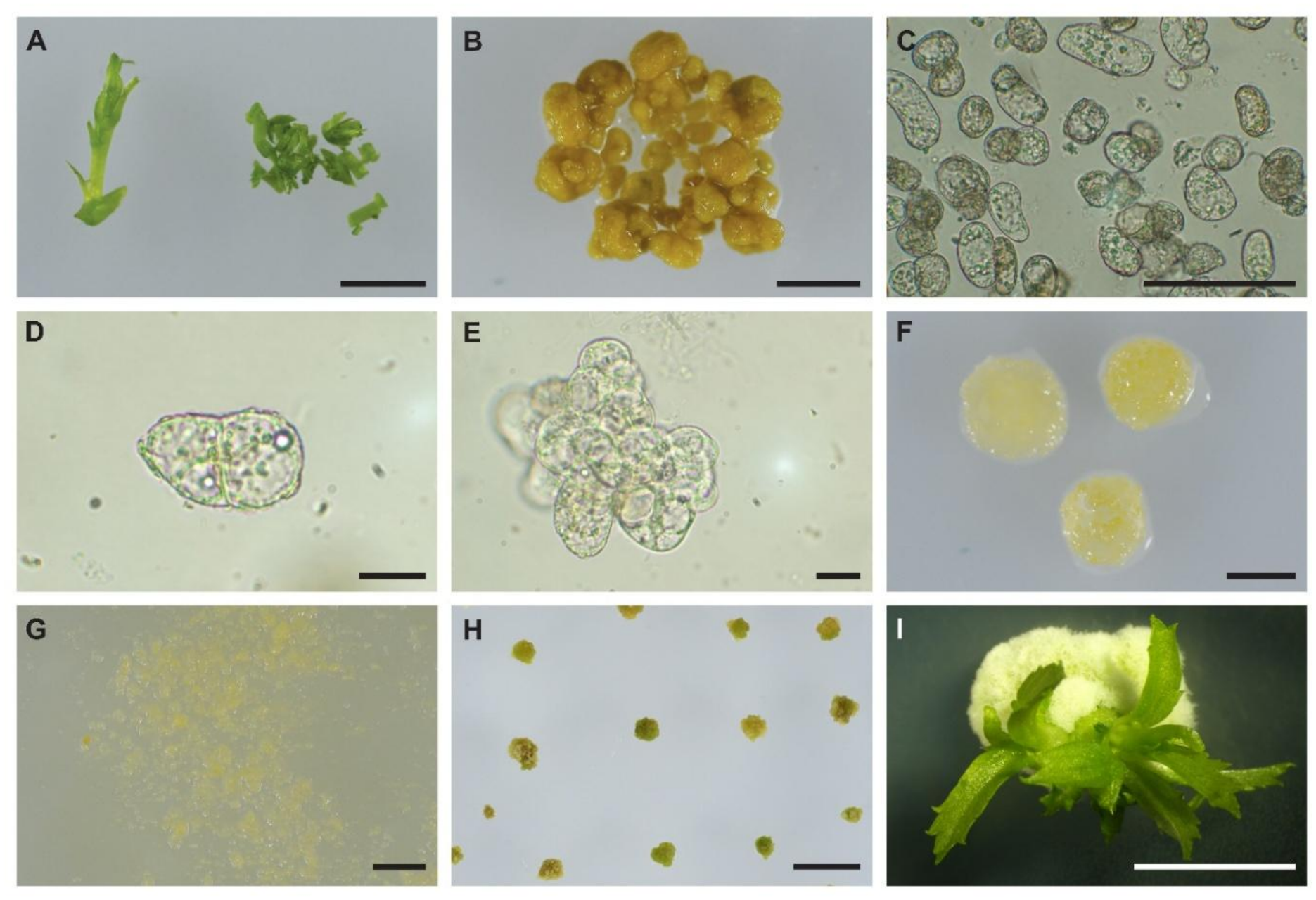
Tissues at different stages of the single cell isolation and shoot regeneration protocol. A) Defoliated in vitro apple shoot used as starting material for suspension cultures. The shoot is cut into smaller pieces and then placed in liquid culture. Scale = 5mm. B) Calli from suspension cultures that produce single cells. Scale = 5 mm. C) Single cells harvested from suspension cultures. Scale = 0.5 mm. D). A dividing single cell embedded in an alginate disk. Scale = 0.1 mm. E) Microcalli embedded in alginate. Scale = 0.1 mm. F) Alginate disks with microcalli. Scale = 1 cm. G) Microcalli released from alginate disks on a mesh. Scale = 1 cm. H) Developing single cell-derived calli. Scale = 1 cm. I) A developing shoot from a suspension cell-derived calli. Scale = 1 mm.

**Fig. 2.**
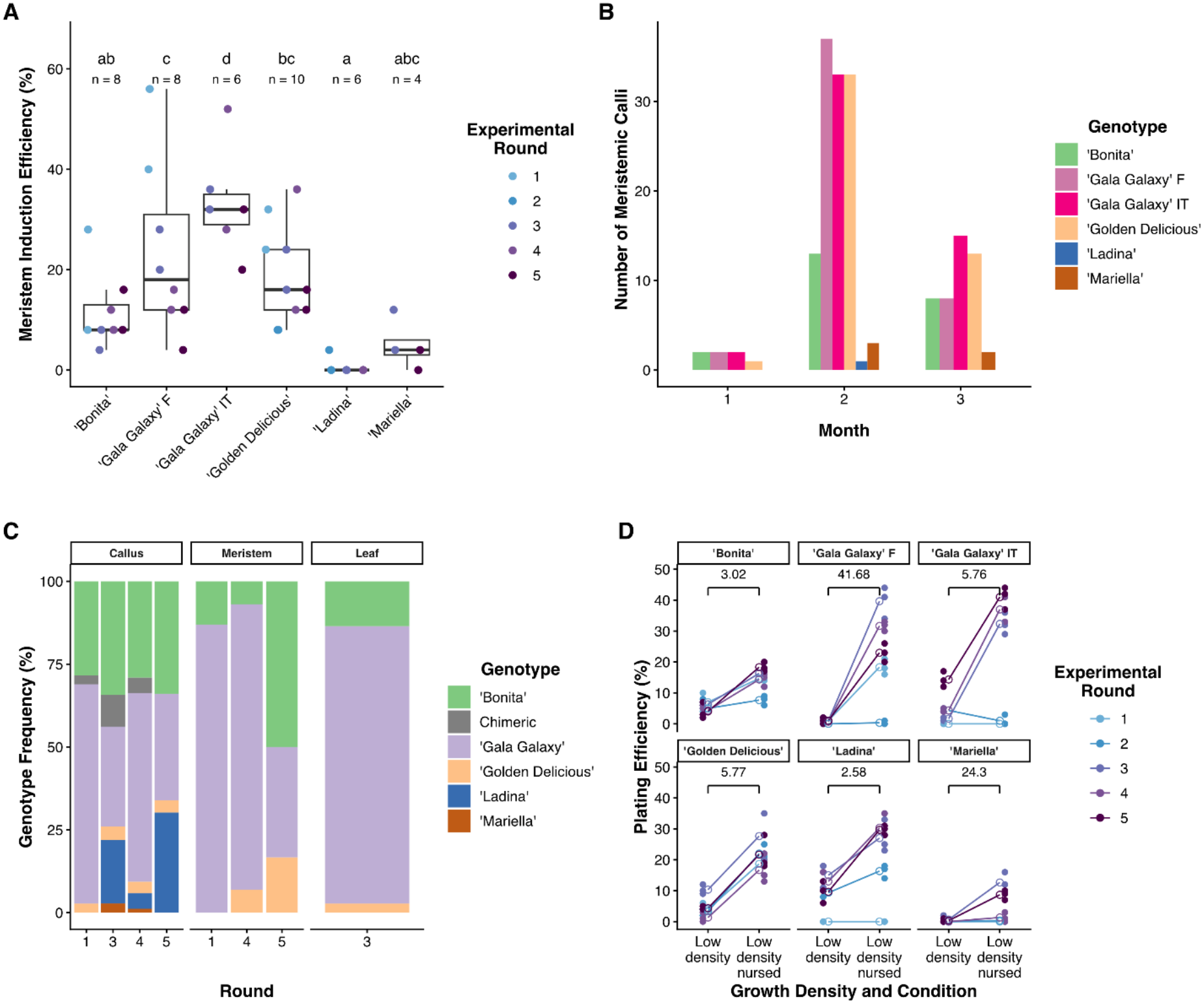
A) Meristem induction after three months of six different genotypes from calli derived from embedded single cells. Significance groups were identified using Bonferroni-adjusted multiple pairwise comparison (α = 0.05). B) Number of calli that newly developed meristems, recorded at one, two and three months post release. C) Percentage of genotypes from calli, meristem tissue, and shoot leaves derived from equally mixed embedded cell suspension of the five different genotypes. Chimeric tissue contains multiple genotypes in the same tissue sample. D) Plating efficiency (PE) assessed 30 days after embedding the cells under low density condition and low density plus nursing. Unfilled points depict the mean for each experimental round. Comparison of PE between non-nursed and nursed embedded cells with odds ratios reported between conditions for each genotype

### Examination of chimerism in tissue regenerated from cultivar mixed suspension

To investigate possible chimerism of the regenerated tissue equal amounts of cells from five genotypes, representing each different cultivars, were mixed before embedding. The released calli, regenerated meristems and leaves from emerging shoots were subsequently genotyped showing that chimeric calli accounted for less than 10% (round 1: 2.7%; round 3: 9.6%; round 4: 4.7%; round 5: 0%), and no chimeric meristems or leaves were detected after organogenesis (Fig. 2C). The quantification of genotypes identified among the calli, meristems and shoots revealed a higher proportion of the genotype ‘Gala Galaxy’ F compared to the other genotypes. Besides the ‘Gala Galaxy’ F, only ‘Bonita’ and ‘Golden Delicious’ were found in meristem and leaf samples, whereas no meristems or leaves of ‘Ladina’ or ‘Mariella’ were detected, even though these genotypes were observed at low frequency as calli (‘Mariella’ in rounds 3 and 4 and ‘Ladina’ in rounds 3, 4, and 5). No chimeric meristems or shoots containing more than one genotype were detected among the regenerated material, with ‘Gala Galaxy’ F showing a larger proportion of meristem regeneration than the other genotypes.

### Cell proliferation promoted by nursing cultures

The counting of proliferating single cells, called plating efficiency (PE), was possible only at a low density of single cells per disk (50 cells/*µ*L instead of 250 cells/*µ*L). The addition of nursing cultures, in the form of alginate disks containing actively proliferating cells embedded at high density, increased PE in almost all experimental rounds, except in samples where no cell proliferation was observed (Fig. 2D). The PE for the low density embedded single cells was significantly dependent on the genotype effect (*χ*^2^ test, *p <* 0.001). The effect of nursing cultures on the PE was interacting with the genotype (*Χ*^2^ test, *p <* 0.001), with ‘Gala Galaxy’ F having the highest likelihood to increase cell proliferation through nursing cultures (*OddsRatio*_‘Gala Galaxy’ F_ = 41.6, *p <* 0.001, Fig. 2D). The addition of nursing cultures to low-density embedded cells increased the likelihood of cell proliferation across all tested genotypes.

## Discussion

We established a robust protocol for the regeneration of apple shoots from suspension culture-derived single cells across multiple cultivars, investigated their single-cell origin, and demonstrated that proliferation at low density can be significantly improved by nursing cultures. Notably, this represents the first report of single-cell regeneration in the economically important cultivars ‘Gala Galaxy’ and ‘Golden Delicious’, which have previously only been regenerated via protoplast-derived F1 or haploid plants (Perales and Schieder, 1993; Patat-Ochatt, 1993). The observed variation in MIE and PE across cultivars indicates that regeneration responses can be influenced by genotype, suggesting that further optimization of culture conditions may be required on a genotype-specific basis. However, for genome editing applications typically focusing on a single cultivar, the practical relevance of such genotypic effects is likely limited unless the edited gene itself directly affects regeneration capacity. The mixing experiment is consistent with, but does not prove, a predominantly single-cell origin of regenerated material at high embedding density. Fusion between calli of the same genotype cannot be excluded, and differences in regeneration capacity between cultivars may allow a more performant genotype to outcompete others and mask multicellular organogenesis. To address this concern, even though our embedding density at 250 cells/ul is moderate (Meyer et al., 2022; Böttcher et al., 2025), the embedding density can be reduced substantially by the addition of nursing cultures to align with densities which proved effective in other species (Nicolia et al., 2020; Liu et el., 2022). As observed in tissue culturing strategies for other woody perennial crops, such as grapevine protoplasts, nursing cultures can significantly improve regeneration efficiency (Tricoli and Debernardi, 2024). Further optimization of nursing cultures and media additives, such as phytosulfokine-α, within this protocol represents promising avenues for improving proliferation and regeneration efficiency. Compared to protoplast-based DNA-free genome editing systems, the presence of a cell wall in suspension culture-derived single cells may impose additional constraints on the delivery of genome editing reagents, potentially requiring more advanced methods such as biolistic approaches (Rocha et al., 2026) or cell-penetrating peptides (Numata et al., 2018). Together with continued optimization of reagent delivery methods, this protocol contributes to the advancement of transgene-free genome editing in apple that can support the adaptation of existing cultivars to current and emerging production challenges and thereby contribute to improved sustainability of apple production systems.

## Materials and Methods

### Plant material and growing conditions

In this study five different apple cultivars maintained in tissue culture were used, including cv. ‘Bonita’, two different ‘Gala Galaxy’ lines (‘Gala Galaxy’ F and ‘Gala Galaxy’ IT), ‘Golden Delicious’, ‘Ladina’, and ‘Mariella’. Shoot tip clones were propagated on shoot propagation medium (SPM, Table S1) according to Vanblaere et al. (2011) with slight modifications. The plants were incubated at 22–25 °C under long-day photoperiod (16 h light/8 h dark).

### Suspension cultures

Suspension cultures were initiated and maintained with the following protocol:

1. Cut the top 1 cm of twelve defoliated shoots into thin slices (0.5 mm-1 mm) and transfer them to a 100 mL Erlenmeyer flask with Silicone sponge closures (#C1046, Sigma-Aldrich) with 15 mL suspension culture medium (SCM, Table S2) derived from Pech and Romani (1979).
2. Seal the Erlenmeyer flask and incubate at 25 °C, under continuous illumination on an orbital shaker at 100 revolutions per minute.
3. Renew the liquid medium weekly with fresh SCM.
4. Rinse the calli with sterile water before adding fresh SCM.
5. After 3 weeks, during the regular weekly medium change, raise the volume of the liquid medium to 50 mL and transfer the suspension culture into a 250 mL Erlenmeyer flask.
6. Single cells floating in the medium can be collected at each weekly medium change.

### Single cell isolation, embedding and microcalli formation

The isolation, embedding and microcalli formation from single cells was done with the following protocol:

1. Seven days after the last medium change, remove the suspension culture from the shaker and let it rest until the larger calli settle at the bottom of the flask.
2. Tilt gently the flask and using a serological pipet, remove carefully the spent culture medium containing the single cells, and filter the liquid through a 40 *µ*m cell strainer (Merck, Darmstadt, Germany; Cat# CLS431750) into a 50 mL centrifuge tube to collect the supernatant containing the single cells.
3. Centrifuge the tube 4 min at 300 relative centrifugal force (rcf) and decant the supernatant by inversion without disturbing the single cells pellet.
4. Wash the single cell pellet twice by adding 5 mL of fresh SCM, centrifuge 4 min at 300 rcf and decant the supernatant by inversion and resuspend in 5 mL of fresh SCM.
5. Count the single cells under a light microscope by using a hemocytometer (BRAND® counting chamber BLAUBRAND® Neubauer improved; #BR717820, Sigma-Aldrich) and adjust the density with SCM. (comment: Here, you adjust to the double of the desired final embedding density and a final embedding density of 250 cells/*µ*L worked best on all tested genotypes)
6. Mix the single cells with an equal amount of alginate embedding solution (Table S3) and transfer by pipetting the mixture onto Ca-agar plates (Table S4) as 250 *µ*L disks for solidification. Let the alginate disks solidify for 30 min - 60 min.
7. Transfer solidified alginate disks in groups of four into small petri dishes (6 cm in diameter), each containing 4 mL liquid regeneration medium (LRM, Table S5) derived from Szankowski et al. (2009).
8. Seal the petri dishes with parafilm and incubate the samples in the dark at 22–25 °C.
9. Renew the LRM every 10 days.
10. After approximately 6–8 weeks, the dividing single cells will develop into microcalli (0.5–1 mm), which are visible to the naked eye and can be released from the alginate matrix.

### Microcalli release and shoot regeneration

The microcalli release and the subsequent meristem induction was done with the following protocol:

1. Transfer one alginate disk into a 2 mL Eppendorf tube containing 1.5 mL of a sodium citrate solution (Table S6).
2. Incubate the disk 15 - 30 min with occasional inversion of the tube until all alginate is dissolved.
3. Centrifuge 2 min (slow deceleration) at 50 rcf and remove the supernatant with a pipette.
4. Wash the released microcalli twice by adding 2 mL LRM, by centrifuging 2 min (slow deceleration) at 50 rcf and removing the liquid with a pipette.
5. Resuspend the washed microcalli in 2 mL LRM. Transfer them with a cut pipette tip onto a nylon mesh placed on a petridish containing agar solidified regeneration medium (SRM, Table S7) derived from Szankowski et al. (2009).
6. Seal the plates with parafilm and incubate them at 22–25 °C in dim light under long-day (LD) photoperiod (16 h light/8 h dark).
7. Allow the calli to grow for 1-2 weeks.
8. Pick the calli with a needle and transfer to a fresh SRM petri dish (25 calli per plate, without mesh) and incubate them at 22–25 °C in light under long-day (LD) photoperiod (16 h light/8 h dark).
9. Transfer the calli to fresh SRM petri dishes every 4 weeks.
10. Meristem forming calli can be transferred to SPM for shoot elongation.
11. Elongated shoots can be propagated via shoot tip culture on SPM.

### Nursing cultures

The nursing treatment consisted of three 250 *µ*l alginate disks (nursing disks) that contained actively proliferating single cells embedded at 250 cells/*µ*L. Three of these nursing disks were applied to a petri dish containing the alginate disks with single cells embedded at low cell density (50 cells/*µ*L) of the same genotype. The nursing effect was assessed by comparing petri dishes containing nursing disks to petri dishes containing only low cell density disks with cells derived from the same suspension cell culture.

### Chimerism assay from mixture of different genotypes

Five genotypes (‘Bonita’, ‘Gala Galaxy’ F, ‘Golden Delicious’, ‘Ladina’, and ‘Mariella’) were chosen for this experiment. Single cells from each cultivar were isolated as described above and then combined in equal proportions. The resulting suspension was adjusted to a final embedding density of 250 cells/*µ*L and cast as 250 *µ*L alginate disks. Groups of four alginate disks of the same suspension mixture were transferred to small petri dishes containing 4 mL LRM.

### Data collection and statistical analysis

#### Assessment of PE and MIE

The PE was calculated as the proportion of 100 embedded single cells that were showing cell division under nursed and non-nursed conditions. The performance of the PE for each condition and genotype has been measured for three alginate disks with low cell density (50 cells/*µ*L) located in the same petri dish. PE was assessed under an inverted microscope 30 days after embedding the single cells at one random position on the alginate disk. Induction of the meristem on calli tissue was assessed three months after microcalli were released from high density alginate disks. Under stereo-microscope, calli were defined as meristemic when one or more meristems had emerged on the tissue. The MIE was calculated by the proportion of meristemic calli in each plate, containing 25 calli, for two plates per genotype and round.

#### Genotyping tissue with SSR markers

The microcalli material for the analysis of the SSR marker was collected 1-2 weeks after microcalli release as described in step 8 of the section “Microcalli release and shoot regeneration”, and frozen at -20 °C. To amplify SSR markers, 50 *µ*L extraction solution (Sigma-Aldrich, Darmstadt, Germany; E7526) was applied to one frozen callus and incubated for 10 minutes at 95 °C in a thermocycler. Subsequent application of 50 *µ*L dilution solution (Sigma-Aldrich, Darmstadt, Germany; D5688) was added before 1 *µ*L of the sample solution was transferred to the PCR reaction mix (Qiagen Multiplex PCR Kit, QIAGEN, Hilden, Germany). Each multiplex PCR 10 *µ*L reaction mix contained 5 *µ*L Multiplex Master Mix, 2 *µ*L Q solution, 1 *µ*L MilliQ Water and 1 *µ*L of the primer mix. The 2 *µ*M primer mixed was prepared in 1x Tris-EDTA buffer consisting of VIC labelled GD12 primer pair (Silfverberg-Dilworth et al., 2006) and 6FAM labelled CH05f06 primer pair (Liebhard et al., 2002), allowing the identification of the cultivars by the allele size of the two PCR products (Table S8). For meristem DNA extraction, the meristems were dissected from corresponding calli, submerged in 100 *µ*L of the extraction solution and subsequently incubated for 10 minutes at 95°C before 100 *µ*L of the dilution solution was added. The same procedure was applied to extract DNA from one young leaf detached from an emerged *in vitro* shoot. The multiplex PCR on meristem samples were performed as for the calli samples. For the PCR reaction on the leaf samples the reagent volumes were doubled except the volume of Q-solution kept at 2 *µ*L and 2 *µ*L extraction-dilution mix was added to reach a total PCR volume of 20 *µ*L. Fragment analysis of the fluorescence-labeled SSR PCR products was performed with ABI3130xl after 1 *µ*L of the 1:100 diluted PCR product was mixed with 8.9 *µ*L HiDi™ Formamide (Applied Biosystems, Waltham, MA, USA, Cat. No. 4311320) and 0.1 *µ*L size standard (GeneScan™-500 LIZ™, Applied Biosystems, Waltham, MA, USA, Cat. No. 4322679). The allele size of the SSR PCR products was determined with the Microsatellite Analysis Software (MSA) provided by Thermofisher Cloud and compared with the marker patterns from pure genotype lines to identify the genotype based on the two SSR markers.

#### Statistical Analysis

Statistical analysis was conducted using R v4.5.0 (R Core Team, 2025) to build a generalized linear mixed model with lme4 v1.1-37 (Bates et al., 2015). The glmer function was applied to model the PE (Equation 1) and MIE (Equation 2), assuming binomial distributed data. For the PE model, the counting data of proliferating cells 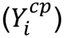 and non-proliferating 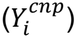 are dependent on the interaction of the genotype effect (*X*_*G,i*_) with the nursing-condition effect (*X*_*C,i*_) and experimental round effect was designated as random factor. For the MIE model, the counting data meristemic calli 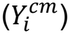 and non-meristemic calli 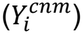 are dependent on the genotype, and the round effect is designated as random. Wald III χ2 test was applied for significance analysis of the fixed effects using the car v3.1-5 package (Fox and Weisberg, 2019). For post hoc analysis, emmeans v1.11.1 (Lenth, 2025) and the multcomp v1.4-29 package (Hothorn et al., 2008) were applied for Bonferroni-adjusted pairwise tests (α = 0.05). Microsoft Copilot GPT-5 was used to refine the R code for analysis and plotting of the data.

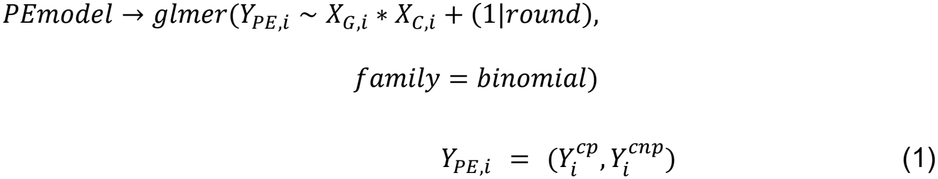

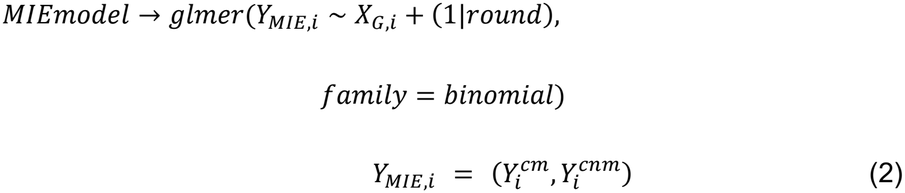

## Acknowledgments

We thank Dr. Mickael Malnoy (FEM, Italy) and Dr. Elisabeth Chevreau (INRAe) for the three *in vitro* lines ‘Golden Delicious’, ‘Gala Galaxy’ IT and F, respectively, Andrea Knauf for maintaining the tissue cultures, Dr. David Stähli and Dr. Simon E. Bull for initiating the protocol approach and Dr. Laura Mathieu for fruitful discussions. Data produced and analyzed in this paper were partly generated in collaboration with the Genetic Diversity Centre (GDC) at ETH Zurich. This work is supported by the Joint Initiative “Engage” funded by the ETH Board, and from the Swiss National Science Foundation (# 31003A_176204 and # 310030_212479). Microsoft Copilot (GPT-5) was used to assist with writing R code for data preparation and statistical analysis. All code was reviewed, tested, and verified by the authors.

## Author contributions statement

X.G. established the protocol and designed the experiments together with G.B. and B.S. The experiments were conducted by X.G. and J.O., while J.O. and S.W. performed the data analysis. G.B. and B.S. acquired funding and supervised the project. All authors discussed the results and contributed to writing the final manuscript.

## Data availability

The meristem counting data, the cell proliferation data and the SSR marker data are available on Zenodo (doi: 10.5281/zenodo.22034955) as excel files including the R scripts to analyze the data. The data is embargoed until publication. For review, the data can be accessed using the following link: SC_reg_data_Zenodo_review

## References

Ai-Ping, D., Hong-Fan, W., and Yu-Fen, C. (1995). Plant regeneration from cotyledon and cell suspension protoplasts of apple (Malus x domestica cv. starkrimson). Plant cell, tissue and organ culture, 40(2):145–149.

Bates, D., Mächler, M., Bolker, B., and Walker, S. (2015). Fitting linear mixed-effects models using lme4. Journal of Statistical Software, 67(1):1–48.

Böttcher, C., McDavid, D., Jermakow, A. M., Iocco-Corena, P., Arunasiri, N., Maffei, S. M., and Boss, P. K. (2025). Efficient DNA-free protoplast gene editing of elite winegrape cultivars for the generation of clones with reduced downy mildew susceptibility. Australian Journal of Grape and Wine Research, 2025(1):8867814.

Charrier, A., Vergne, E., Dousset, N., Richer, A., Petiteau, A., and Chevreau, E. (2019). Efficient targeted mutagenesis in apple and first time edition of pear using the crispr-cas9 system. Frontiers in Plant Science, 10:40.

Fox, J. and Weisberg, S. (2019). An R Companion to Applied Regression. Sage, Thousand Oaks CA, third edition.

Grzebelus, E., Szklarczyk, M., Gren, J., Sniegowska, K., Jopek, M., Kacińska, I., and Mrozek, K. (2012). Phytosulfokine stimulates cell divisions in sugar beet mesophyll protoplast cultures. Plant Growth Regulation, 67(1):93–100.

Henshaw, G. G., Jha, K. K., Mehta, A. R., Shakeshaft, D. J., and Street, H. E. (1966). Studies on the growth in culture of plant cells: I. growth patterns in batch propagated suspension cultures. Journal of Experimental Botany, 17(51):362–377.

Hothorn, T., Bretz, F., and Westfall, P. (2008). Simultaneous inference in general parametric models. Biometrical Journal, 50(3):346–363.

Kiełkowska, A. and Adamus, A. (2019). Peptide growth factor phytosulfokine stimulates cell divisions and enhances regeneration from Brassica oleracea var. capitata protoplast culture. Journal of Plant Growth Regulation, 38(3):931–944.

Lenth, R. V. (2025). emmeans: Estimated Marginal Means, aka Least-Squares Means. R package version 1.11.2-8.

Liebhard, R., Gianfranceschi, L., Koller, B., Ryder, C. D., Tarchini, R., Van De Weg, E., and Gessler, C. (2002). Development and characterisation of 140 new microsatellites in apple (Malus x domestica Borkh.). Molecular Breeding, 10:217–241.

Liu, Y., Andersson, M., Granell, A., Cardi, T., Hofvander, P., and Nicolia, A. (2022). Establishment of a DNA-free genome editing and protoplast regeneration method in cultivated tomato (Solanum lycopersicum). Plant Cell Reports, 41(9):1843–1852.

Malnoy, M., Viola, R., Jung, M.-H., Koo, O.-J., Kim, S., Kim, J.-S., Velasco, R., and Kanchiswamy, C. N. (2016). Dna-free genetically edited grapevine and apple protoplast using crispr/cas9 ribonucleoproteins. Frontiers in Plant Science, 7:1904.

Matsubayashi, Y., Takagi, L., and Sakagami, Y. (1997). Phytosulfokine-α, a sulfated pentapeptide, stimulates the proliferation of rice cells by means of specific high- and low-affinity binding sites. Proceedings of the National Academy of Sciences, 94(24):13357–13362.

Maćkowska, K., Jarosz, A., and Grzebelus, E. (2014). Plant regeneration from leaf-derived protoplasts within the daucus genus: Effect of different conditions in alginate embedding and phytosulfokine application. Plant Cell, Tissue and Organ Culture, 117(2):241–252.

Menbari, A., Bahramnejad, B., Abuzaripoor, M., Shahmansouri, E., and Zarei, M. A. (2021). Establishment of callus and cell suspension cultures of granny smith apple fruit and antityrosinase activity of their extracts. Scientia Horticulturae, 286:110222.

Meyer, C. M., Goldman, I. L., Grzebelus, E., and Krysan, P. J. (2022). Efficient production of transgene-free, gene-edited carrot plants via protoplast transformation. Plant Cell Reports, 41(4):947–960.

Nicolia, A., Fält, A.-S., Hofvander, P., and Andersson, M. (2020). Protoplast-based method for genome editing in tetraploid potato. In Tripodi, P., editor, Crop Breeding. Methods in Molecular Biology, vol 2264, pages 177–186. Humana, New York, NY.

Numata, K., Horii, Y., Oikawa, K., Miyagi, Y., Demura, T., and Ohtani, M. (2018). Library screening of cell-penetrating peptide for by-2 cells, leaves of arabidopsis, tobacco, tomato, poplar, and rice callus. Scientific Reports, 8.

Patat-Ochatt, E. M. (1993). Régénération de plantes à partir de protoplastes de pommier (Malus × domestica Borkh.): étude des exigences de culture pour différents génotypes apparentés de ploïdie différente. PhD thesis, Université de Rennes 1.

Patat-Ochatt, E. M., Ochatt, S. J., and Power, J. B. (1988). Plant regeneration from protoplasts of apple rootstocks and scion varieties (Malus X domestica borkh.). Journal of Plant Physiology, 133(4):460–465.

Pech, J.-C. and Romani, R. J. (1979). Senescence of pear fruit cells cultured in a continuously renewed, auxin-deprived medium. Plant Physiology, 64(5):814–817.

Perales, E. and Schieder, O. (1993). Plant regeneration from leaf protoplasts of apple. Plant Cell, Tissue and Organ Culture, 34(1):71–76.

R Core Team (2025). R: A Language and Environment for Statistical Computing. R Foundation for Statistical Computing, Vienna, Austria.

Rocha, D. C., Omoregbee, M. O., Luo, W., Fang, H., Ye, Q., Liu, Y., Li, G., Mascoveto, J., De Souza, A. A., Coleman, G., Culver, J. N., and Qi, Y. (2026). Transgene-free genome editing in citrus and poplar meristem tissues via biolistic ribonucleoprotein delivery of crispr-cas9. Plant Cell Reports, 45:58.

Saito, A. and Suzuki, M. (1999). Plant regeneration from meristem-derived callus protoplasts of apple (Malus domestica cv. fuji). Plant Cell Reports, 18:549–553.

Shillito, R. D., Paszkowski, J., and Potrykus, I. (1983). Agarose plating and a bead type culture technique enable and stimulate development of protoplast-derived colonies in a number of plant species. Plant Cell Reports, 2(5):244–247.

Silfverberg-Dilworth, E., Matasci, C. L., Van de Weg, W. E., Van Kaauwen, M. P. W., Walser, M., Kodde, L. P., Soglio, V., Gianfranceschi, L., Durel, C. E., Costa, F., Yamamoto, T., Koller, B., Gessler, C., and Patocchi, A. (2006). Microsatellite markers spanning the apple (Malus x domestica borkh.) genome. Tree Genetics & Genomes, 2:202–224.

Szankowski, I., Waidmann, S., Degenhardt, J., Patocchi, A., Paris, R., Silfverberg-Dilworth, E., Broggini, G. A. L., and Gessler, C. (2009). Highly scab-resistant transgenic apple lines achieved by introgression of HcrVf2 controlled by different native promoter lengths. Tree Genetics & Genomes, 5(2):349–358.

Thorpe, T. A. (1994). Morphogenesis and regeneration. In Vasil, I. K. and Thorpe, T. A., editors, Plant Cell and Tissue Culture, pages 17–36. Kluwer Academic Publishers.

Tricoli, D. M. and Debernardi, J. M. (2024). An efficient protoplast-based genome editing protocol for Vitis species. Horticulture Research, 11(1):uhad266.

Tricoli, D. M., Hein, M. B., and Carnes, M. G. (1986). Culture of soybean mesophyll protoplasts in alginate beads. Plant Cell Reports, 5(5):334–337.

Vanblaere, T., Szankowski, I., Schaart, J., Schouten, H. J., Flachowsky, H., Broggini, G. A. L., and Gessler, C. (2011). The development of a cisgenic apple plant. Journal of Biotechnology, 154:304–311.

Wallin, A. and Johansson, L. (1990). Plant regeneration from leaf mesophyll protoplasts of in vitro cultured shoots of a columnar apple. Journal of plant physiology, 135(5):565–570.

Woo, J. W., Kim, J., Kwon, S. I., Corvalán, C., Cho, S. W., Kim, H., Kim, S.-G., Kim, S.-T., Choe, S., and Kim, J.-S. (2015). Dna-free genome editing in plants with preassembled crispr-cas9 ribonucleoproteins. Nature biotechnology, 33(11):1162–1164.

